# When annotators disagree: the reliability of cell-type annotation in single-cell RNA-seq

**DOI:** 10.64898/2026.12.05.771613

**Authors:** Zhiqian Zhai, Chengfeng Jiang, Ziqi Rong, Shuyang Qian, Will Bodeau, Xinzhou Ge, STATS M254 (Spring 2024, Winter 2025) Students, Jingyi Jessica Li

**Affiliations:** Department of Statistics and Data Science, University of California, Los Angeles, CA 90095; Bioinformatics Interdepartmental Program, University of California, Los Angeles, CA, 90095; Department of Mathematics, University of California, Los Angeles, CA 90095; Department of Statistics, Oregon State University, Corvallis, OR 97331; Biostatistics Program, Public Health Science Division, Fred Hutchinson Cancer, Seattle, WA 98109; Department of Biostatistics, University of Washington, Seattle, WA 98195

## Abstract

Cell-type annotation involves identifying cell populations and assigning biological identities as labels. Graduate student annotations reveal similar cell partitions can receive different labels, particularly at fine-grained resolutions. Transcriptomic separation, marker gene evidence, and prior expectations may affect annotation reliability. We advocate evaluating partitions and labels separately and reporting supporting evidence.

## 1 Cell-type annotation involves more than identifying cell populations

Cell-type annotation assigns biological labels to individual cells in scRNA-seq data, enabling cross-dataset comparisons and interpretation of changes in cell-type proportions and gene expression [1]. This process involves two distinct problems: identifying cell populations based on their gene expression profiles and assigning biological identities as labels to these populations. Reliability in the former does not guarantee reliability in the latter (Figure 1a). Although various automated annotation methods have been proposed [2, 3], expert manual annotation remains common, especially when reference datasets with reliable cell-type labels are unavailable or automated annotations have low confidence [4].

**Figure 1:**
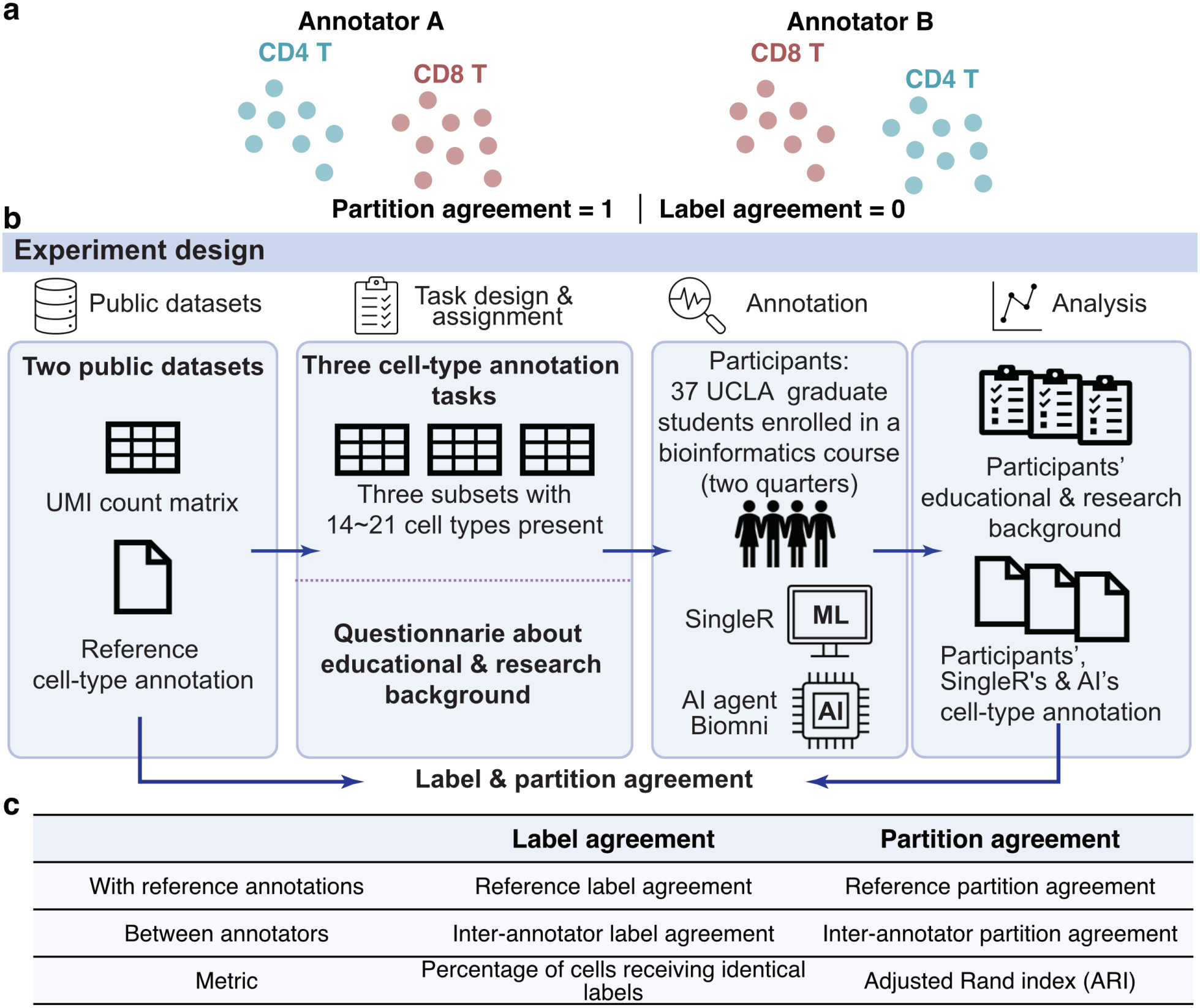
Conceptual framework, experimental design, and evaluation of cell-type annotation. **a, Illustration of the separation between cell-partition agreement and biological label agreement.** Two annotators produce identical cell partitions but assign different biological identities, resulting in perfect partition agreement but no label agreement. **b, Experimental design for evaluating human and automated cell-type annotation**. Two public scRNA-seq datasets, from bone marrow and pancreas, with published reference annotations were used to construct three annotation tasks. Participants received independently sampled subsets containing 90% of the cells from their assigned datasets and performed manual annotation using Seurat. Their annotations, computational choices, selected marker genes, and educational and research backgrounds were collected. Two automated approaches, the reference-based annotation method SingleR and the AI agent Biomni, were also evaluated. **c, Evaluation framework used in this study distinguishing label agreement from partition agreement, both with respect to the reference annotations and between annotators**. Label agreement measures the percentage of compared cells receiving identical biological labels, whereas partition agreement is quantified using the adjusted Rand index (ARI), which is invariant to label names.

Human judgment is involved in both problems in manual cell-type annotation. Decisions regarding preprocessing, dimensionality reduction, and clustering can influence cell partitions, whereas the selection and interpretation of marker genes can influence the labels assigned to cell populations. Although software packages such as Seurat [5] and Scanpy [6] support these steps, annotators must make decisions throughout the workflow. Existing benchmarking studies have focused largely on computational methods for identifying cell populations [7, 8], with less attention to how annotators assign biological identities as labels to these populations. How human judgment contributes to annotation variability thus remains poorly understood [4].

To examine annotation variability arising from human judgment, we collected scRNA-seq cell-type annotations from 37 graduate students in a statistical bioinformatics course (Figure 1b). Participants completed three annotation tasks following a prescribed workflow in Seurat v5, while independently choosing computational methods, tuning parameters, and selecting marker genes from published literature or databases. The two bone marrow tasks involved datasets [9] containing all 21 reference cell types in the first task and subsets of them (14–15 cell types) in the second task. The third task involved identifying two pancreatic cell types that might or might not be present [10]. For each task, participants received independently sampled subsets containing 90% of the cells from their assigned dataset. Thus, participants assigned the same dataset annotated overlapping but not identical sets of cells. Participants were informed of the potential cell types but not which were actually present. We collected their annotations, analytical choices, and educational and research backgrounds (Supplementary Materials Sections 1–4).

We evaluated participants’ annotations by comparing them with published expert reference annotations and with one another. For each comparison, we measured agreement in both labels and cell partitions (Figure 1c). Because participants received different subsets of cells, we restricted each comparison to *shared cells*, defined as cells present in both datasets assigned for annotation in an inter-annotator comparison or in both the participant’s dataset and the reference dataset in a reference-based comparison. We defined *label agreement* as the percentage of shared cells receiving identical labels and measured *partition agreement* using the adjusted Rand index (ARI), which is invariant to label names (Equations 4.1 and 4.2 in Supplementary Materials). An ARI of 1 indicates identical cell partitions, whereas an ARI of 0 indicates agreement expected by chance. We refer to these measures as *reference label agreement* and *reference partition agreement* when comparing participants’ annotations with the reference annotations, and as *inter-annotator label agreement* and *inter-annotator partition agreement* when comparing participants’ annotations with one another. Although established by researchers with relevant biological expertise, reference annotations may themselves reflect human judgment. Thus, agreement with the reference annotations should not be equated with biological accuracy. Moreover, the computational methods used to establish the reference annotations partly overlapped with those used by our participants (Supplementary Materials Section 5). This overlap should be considered when interpreting agreement with the reference annotations. We evaluated all four measures at both fine-grained (e.g., CD4 T cells) and coarse-grained (e.g., T cells) annotation resolutions (Supplementary Materials Table S2).

## 2 Agreement in cell partitions does not guarantee agreement in labels

We observed substantial annotation variability across participants, particularly at fine-grained resolution. For the two bone marrow tasks, median fine-grained reference label agreement was 49.7% and 55.1%, increasing to 83.2% and 81.9% at coarse-grained resolution, respectively (Figure 2a). Reference label agreement also varied considerably across participants, with standard deviations of 19.8 and 21.8 percentage points at fine-grained resolution and 22.7 and 22.1 percentage points at coarse-grained resolution.

**Figure 2:**
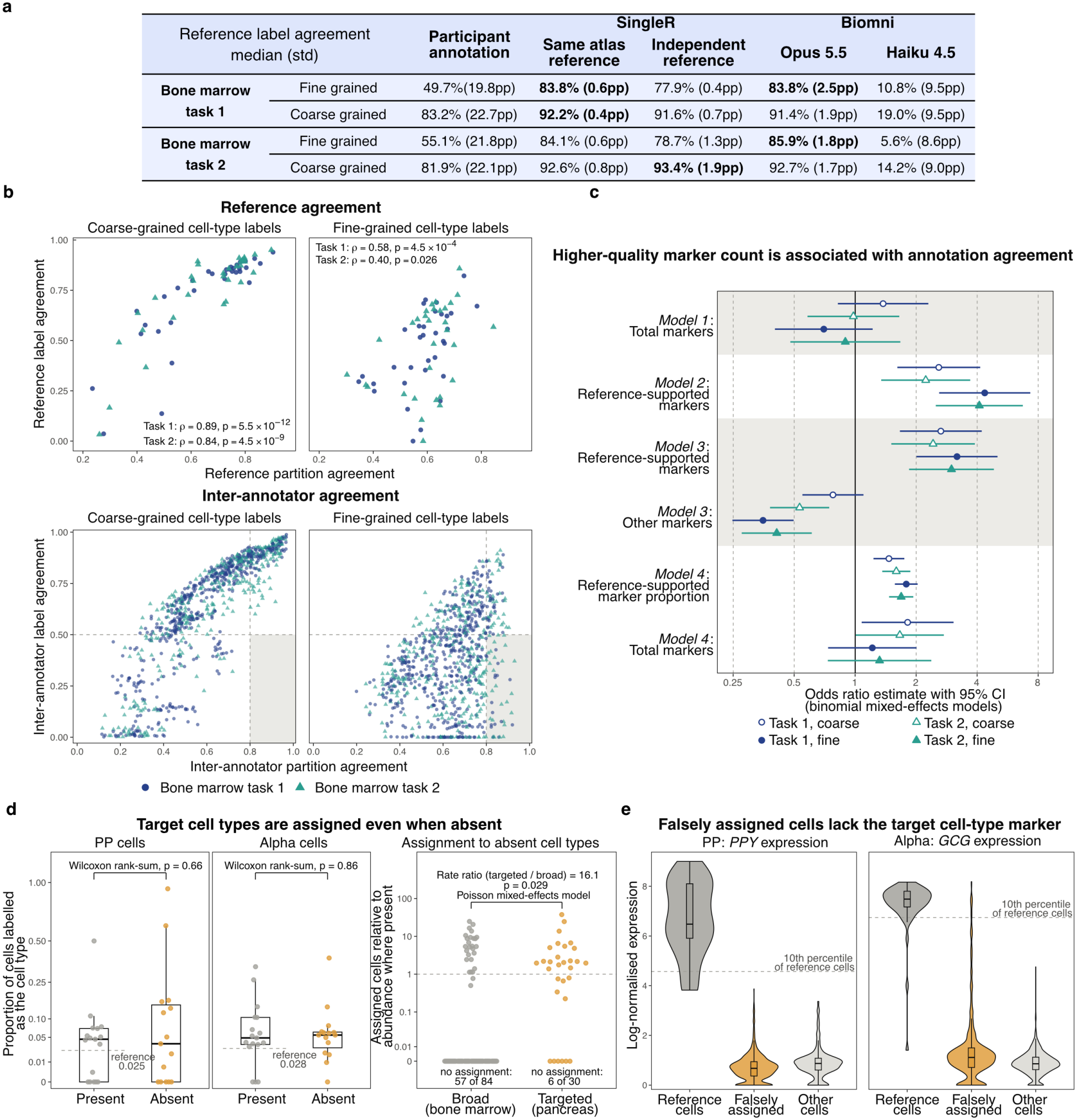
Variability in human cell-type annotation and its associations with clustering, marker selection, and prior expectations. **a, Comparison of fine-grained and coarse-grained reference label agreement with expert reference annotations.** Across two bone marrow tasks, the table shows the median (standard deviation) reference label agreement for human participants, SingleR, and Biomni. Standard deviations are expressed in percentage points (pp). **b, Relationships between partition agreement and label agreement**. Top, participant-level label agreement versus partition agreement with the expert reference. Bottom, pairwise partition agreement between participants versus the proportion of shared cells receiving identical labels. Shaded regions highlight participant pairs with high partition agreement (ARI *≥* 0.8) but different labels for more than half of their shared cells. **c, Odds ratios and 95% confidence intervals from binomial mixed-effects models**. We examined the associations between reference label agreement and total marker count (model 1), high-quality marker count (model 2), high-quality and other marker counts (model 3), and high-quality marker proportion adjusted for total marker count (model 4). **d, Assignment of target cell-type labels in datasets containing or lacking the corresponding populations**. Left, participant-level proportions of cells labelled as PP or alpha cells, compared using two-sided Wilcoxon rank-sum tests. Dashed lines indicate the reference abundances of the target populations. Right, assignments to absent cell types in the broadly directed bone marrow task and targeted pancreas task, expressed relative to their abundance when present. **e, Distributions of marker gene (*PPY* and *GCG*) expression in PP and alpha cells among reference cells, falsely assigned cells when actually absent, and other cells**. Dashed lines indicate the 10th percentile of marker expression in the corresponding reference cell populations.

To examine annotation variability independently of the reference annotations, we evaluated inter-annotator label agreement. Median fine-grained inter-annotator label agreement was only 37.3% and 37.1% in the two bone marrow tasks, respectively. Among cells annotated by at least five participants, the median number of distinct fine-grained labels per cell was 5 and 4 in the two tasks, respectively, while the median number of participants annotating each cell was 15 and 9, respectively.

The low inter-annotator label agreement raises a question: do participants disagree on cell partitions, labels, or both? To address this question, we calculated reference partition agreement and inter-annotator partition agreement using cell partitions defined by final cell-type labels at fine-grained and coarse-grained resolutions. These cell partitions may differ from those obtained before label assignment, as participants may revisit their clustering decisions during label assignment.

Across participants, median fine-grained reference partition agreement was 0.59 and 0.62 in the two bone marrow tasks, respectively, increasing to 0.73 and 0.72 at coarser resolution. Reference partition agreement was moderately correlated with reference label agreement at fine-grained resolution (Task 1: Spearman’s *ρ* = 0.58, *P* = 0.00045; Task 2: *ρ* = 0.40, *P* = 0.026). The corresponding correlations at coarse-grained resolution were stronger (*ρ* = 0.89 and 0.84, respectively; Figure 2b).

More strikingly, high inter-annotator partition agreement did not necessarily imply high inter-annotator label agreement, as participants could produce highly similar cell partitions while assigning different labels. Among participant pairs with high fine-grained inter-annotator partition agreement (ARI *≥* 0.8), median inter-annotator label agreement was only 62.3% and 54.4% in the two bone marrow tasks, respectively. Moreover, 32.0% and 44.1% of these participant pairs, respectively, assigned different labels to more than half of their shared cells. In contrast, among participant pairs with similarly high coarse-grained inter-annotator partition agreement, median inter-annotator label agreement was 91.2% and 89.4% in the two tasks, respectively, and no pair assigned different labels to more than half of their shared cells (Figure 2b).

These findings reveal that similar cell partitions can receive markedly different labels, particularly at fine-grained resolution. Evaluating agreement in cell partitions and labels separately is therefore important for understanding annotation reliability.

## 3 Label agreement is associated with transcriptomic separation and marker gene evidence

Identifying cell populations requires evidence that they are distinguishable based on their gene expression profiles. For example, ClusterDE [11] assesses statistical evidence for differential gene expression between computationally identified clusters while accounting for the use of the same data for clustering and differential expression analysis. However, evidence supporting cell partitions does not establish which biological identities should be assigned as labels to cell populations. We therefore examined two factors associated with label agreement: the separation of cell populations in gene expression space, which we refer to as *transcriptomic separation*, and the marker gene evidence supporting assigned labels.

Label agreement varied considerably across cells and cell types. To quantify transcriptomic separation, we calculated silhouette widths based on the reference annotations in a space defined by 50 principal components. Higher silhouette widths indicate greater separation from other reference cell types relative to the distances among cells of the same reference cell type.

At the individual-cell level, we defined *cell-level reference label agreement* as the percentage of participants assigning a cell its reference label. We examined its association with the cell’s silhouette width, with both measures evaluated at fine-grained resolution. Cell-level reference label agreement was positively correlated with transcriptomic separation in both bone marrow tasks (Task 1: Spearman’s *ρ* = 0.45, *P* < 0.001; Task 2: *ρ* = 0.42, *P* < 0.001; Figure S7).

At the cell-type level, we calculated the mean silhouette width of cells belonging to each reference cell type and the median reference label agreement across participants for that cell type. We performed these analyses separately for the 21 fine-grained and nine coarse-grained reference cell types (Figure S6). Transcriptomic separation was positively correlated with reference label agreement at coarse-grained resolution (*n* = 9 cell types per task; Task 1: *ρ* = 0.49, *P* = 0.19; Task 2: *ρ* = 0.70, *P* = 0.043), with smaller correlations at fine-grained resolution (*n* = 21 cell types per task; Task 1: *ρ* = 0.34, *P* = 0.14; Task 2: *ρ* = 0.44, *P* = 0.048).

Beyond reference label agreement, we examined whether transcriptomic separation was associated with label consensus among participants. For each cell, we defined *inter-annotator label consensus* as the percentage of participants assigning the most frequently assigned label among participants who assigned a label to that cell. We averaged this percentage across cells of each reference cell type. Transcriptomic separation was positively correlated with inter-annotator label consensus at both coarse-grained resolution (Task 1: *ρ* = 0.40, *P* = 0.29; Task 2: *ρ* = 0.60, *P* = 0.097) and fine-grained resolution (Task 1: *ρ* = 0.38, *P* = 0.094; Task 2: *ρ* = 0.48, *P* = 0.029).

These positive correlations suggest that greater transcriptomic separation is associated with higher reference label agreement and inter-annotator label consensus. However, the generally moderate correlations suggest that transcriptomic separation alone does not fully account for annotation variability. The small numbers of cell types also limit the statistical power of the cell-type-level analyses.

Because assigning biological identities as labels relies on the selection and interpretation of marker genes, we examined associations between participant-selected marker genes and reference label agreement for individual reference cell types. For each participant and reference cell type, we modeled the number of cells receiving the reference label using a binomial mixed-effects model, accounting for the number of cells evaluated. We included random effects for participants, reference cell types, and their interactions to account for variability in reference label agreement across participants, across cell types, and across specific participant–cell-type pairs. We considered four model specifications, fitted separately for each bone marrow task and annotation resolution (Supplementary Materials Section 6.1; Figure 2c). The four specifications differed in their predictors: (1) total marker count, (2) reference-supported marker count, (3) reference-supported and other marker counts, and (4) the proportion of reference-supported markers and total marker count. We defined *reference-supported markers* as participant-selected marker genes meeting predefined upregulation criteria in the corresponding reference cell type relative to all other cells. This definition reflects consistency with the reference annotations rather than independent evidence of biological marker validity.

To interpret the estimated associations, we report odds ratios, with values above and below 1 indicating positive and negative associations, respectively, with the probability of a cell receiving its reference label. We applied a log_2_ transformation to marker counts after adding 1 to accommodate zero counts. The reported odds ratios therefore correspond to approximately doubling the marker count (more precisely, doubling the marker count plus 1, e.g., increasing from 9 to 19 markers). Total marker count was not significantly associated with reference label agreement (odds ratios of 0.70–1.37; all *P ≥* 0.21). In contrast, reference-supported marker count was positively associated with reference label agreement across both tasks and annotation resolutions (odds ratios of 2.23– 4.36; all *P* ≤ 1.9 × 10^−3^).

When reference-supported and other marker counts were included in the same model, reference-supported marker count remained positively associated with reference label agreement (odds ratios of 2.42–3.18; all *P* ≤ 2.6 × 10^−4^), whereas other marker count showed negative associations (odds ratios of 0.35–0.78; three *P* ≤ 0.001 and one *P* = 0.15). After accounting for total marker count, the proportion of reference-supported markers was positively associated with reference label agreement across both tasks and annotation resolutions (odds ratios of 1.47–1.79 per 10-percentage-point increase; all *P* ≤ 1.9 × 10^−5^). After accounting for the proportion of reference-supported markers, total marker count was positively associated with reference label agreement at coarse-grained resolution (odds ratios of 1.81 and 1.66; *P* = 0.025 and 0.047, respectively), but the associations were not statistically significant at fine-grained resolution (odds ratios of 1.21 and 1.32; *P* = 0.45 and 0.36, respectively).

Together, these results suggest that the number and proportion of reference-supported markers are more consistently associated with reference label agreement than total marker count alone. At a fixed proportion of reference-supported markers, increasing total marker count also increases reference-supported marker count. Our results suggest that this simultaneous increase is associated with higher reference label agreement at coarse-grained resolution, with weaker statistical evidence at fine-grained resolution. However, these associations do not establish causal effects of marker gene selection on reference label agreement. For example, participants’ biological knowledge of a particular cell type may confound these associations, as it may influence both their selection of marker genes and their assignment of labels.

Beyond marker gene selection, we examined associations of reference label agreement with participants’ educational backgrounds, research experience, and computational choices. None of these associations were statistically significant after multiple-testing correction (Supplementary Materials Section 9). Given the limited number of participants, these results do not rule out the importance of these factors in annotation reliability.

## 4 Prior expectations may influence label assignment

In addition to transcriptomic separation and marker gene evidence, prior expectations about which cell types are present may influence label assignment. Unlike the bone marrow tasks, in which participants considered 21 potential cell types, the pancreas task specifically directed participants to identify two target cell types: pancreatic polypeptide (PP) cells and alpha cells. Participants were informed that the human pancreas usually contains these cell types and were asked to annotate them if present. They received datasets that either contained both target cell types or lacked both, without knowing whether the target cell types were present. Despite being allowed to report their absence, participants frequently assigned PP and alpha labels to cells in datasets lacking both target cell types. Among the 15 participants receiving such datasets, 10 assigned the PP label and 14 assigned the alpha label to at least one cell. For each target cell type, we calculated the percentage of each participant’s labeled cells receiving the label of that cell type. The median percentages did not differ significantly between participants receiving datasets containing and lacking the target cell types (PP: 4.6% versus 3.7%, *P* = 0.66; alpha: 4.9% versus 5.5%, *P* = 0.86; Figure 2d).

We further examined the marker gene evidence supporting these false-positive label assignments (Figure 2e). In datasets lacking the target cell types, 95% of cells assigned the PP label had non-endocrine reference labels, predominantly acinar cell labels. Thus, these false-positive label assignments extended beyond confusion among closely related endocrine cell types. In contrast, 24% of cells assigned the alpha label had reference labels for other endocrine cell types. We examined the expression of *PPY* and *GCG*, marker genes for PP and alpha cells, respectively. We defined expression thresholds for *PPY* and *GCG* as the 10th percentiles of their expression among reference PP and alpha cells, respectively. None of the cells falsely assigned the PP label had *PPY* expression above the *PPY* threshold, and only 2.1% of the cells falsely assigned the alpha label had *GCG* expression above the *GCG* threshold.

These observations are consistent with a possible influence of prior expectations, particularly confirmation bias, whereby annotators may feel compelled to assign expected labels despite limited supporting evidence. To further examine the possible influence of prior expectations, we compared the pancreas task, in which participants were specifically directed to identify two target cell types, with the second bone marrow task, in which participants considered 21 potential cell types, six or seven of which were absent from each participant’s dataset, without being directed to identify particular cell types. For each participant and each cell type that might be absent from their assigned dataset, we calculated the percentage of cells assigned the label of that cell type. The median percentage across these participant–cell-type pairs was 5.3% in the pancreas task and 0% in the second bone marrow task. We also calculated the percentage of participant–cell-type pairs in which the participant assigned at least one cell the label of the absent cell type: 80% in the pancreas task and 32% in the second bone marrow task.

However, the higher frequency of false-positive label assignments in the pancreas task may also reflect differences in cell-type rarity and annotation difficulty between the two tasks. For each absent cell type, we considered participants whose assigned datasets contained that cell type. We defined its abundance as the proportion of cells with that reference label among all cells in a participant’s assigned dataset, and its detection rate as the proportion of cells with that reference label that the participant assigned the same label, both averaged across these participants. We fitted a Poisson mixed-effects model to the number of cells assigned the label of the absent cell type for each participant–cell-type pair. The model included a binary indicator distinguishing the pancreas task from the second bone marrow task and accounted for cell-type abundance and detection rate. We included a participant-level random intercept to account for repeated observations from the same participant and an observation-level random intercept to account for overdispersion (Supplementary Materials Section 6.2). The exponentiated coefficient of the task indicator was 16.1 (95% confidence interval [1.3, 196], *P* = 0.029), indicating a higher rate of false-positive label assignments in the pancreas task. However, this association does not establish a causal effect of prior expectations on label assignment because the two tasks also differed in tissue and cell types.

## 5 What automation can and cannot resolve

Given the observed variability in manual cell-type annotation, can automated approaches reduce this variability, and what limitations remain? We examined two approaches: SingleR [12], which assigns cell-type labels by comparing gene expression profiles with annotated reference datasets, and Biomni [13], an AI agent capable of executing computational biology workflows, including cell-type annotation.

Using four other healthy donors from the same atlas as reference [9], SingleR achieved median fine-grained reference label agreement of 83.8% and 84.1% in the two bone marrow tasks, compared with 49.7% and 55.1% for participants, respectively. At coarse-grained resolution, SingleR achieved median reference label agreement of 92.2% and 92.6%, compared with 83.2% and 81.9% for participants (Figure 2a). When an external reference atlas was used instead [14], median fine-grained reference label agreement decreased to 77.9% and 78.7%, whereas coarse-grained reference label agreement remained high (91.6% and 93.4%). SingleR’s reference label agreement varied little across participants’ assigned datasets, with standard deviations ranging from 0.44 to 1.85 percentage points across two reference sources (other donors from the same atlas and an external atlas), two annotation resolutions, and two tasks.

To limit API costs, we evaluated Biomni on a randomly selected subset of ten participants, five whose assigned pancreas datasets contained PP and alpha cells and five whose assigned pancreas datasets lacked both cell types. We provided Biomni with the same datasets, materials, and instructions as these participants. We evaluated two configurations: our modified implementation of Biomni with Opus 5.5 and the original implementation with Haiku 4.5. Our modified Biomni completed all ten workflows, achieving median fine-grained reference label agreement of 83.8% and 85.9% in the two bone marrow tasks, with standard deviations ranging from 1.7 to 2.5 percentage points across tasks and annotation resolutions. In contrast, unmodified Biomni returned annotations for only four of the ten workflows, with median fine-grained reference label agreement of 10.8% and 5.6% among completed workflows. Failed workflows involved unresolved execution errors, departures from the prescribed R workflow, or no evidence in the execution logs that the instruction file had been read. Nevertheless, Biomni reported all failed workflows as complete. In addition, two completed workflows generated incorrect Ensembl gene identifiers for marker genes rather than obtaining them from an annotation resource (Supplementary Materials Section 7.2). The average API cost per workflow was approximately $6.33 for our modified Biomni with Opus 5.5 and $1.50 for unmodified Biomni with Haiku 4.5, illustrating a trade-off between annotation performance and API cost in our evaluation.

Interestingly, SingleR achieved the highest median reference label agreement at coarse-grained resolution, whereas our modified Biomni with Opus 5.5 matched or exceeded SingleR at fine-grained resolution (Figure 2a). These results suggest that the relative performance of automated approaches may depend on annotation resolution. Reference-based methods such as SingleR transfer existing cell-type labels rather than requiring annotators to select and interpret marker genes. However, their performance depends on the quality, coverage, and compatibility of reference datasets, and they may propagate human annotation judgments underlying the reference labels. AI agents can automate both computational and interpretive decisions and potentially draw on biological knowledge beyond a single reference atlas. The substantial difference in performance between the two Biomni configurations highlights the dependence of AI-assisted annotation on the underlying AI models and their implementation.

As AI models become increasingly powerful, automated approaches may substantially reduce the need for manual cell-type annotation. However, reducing annotation variability does not necessarily resolve uncertainty in assigning biological identities as labels. This distinction is particularly important for understudied tissues and previously uncharacterized cell types, for which reliable reference annotations and established marker genes may be limited. Regardless of whether cell-type labels are assigned by human annotators or automated approaches, reliable biological evidence is needed to support label assignments. Understanding human subjectivity in cell-type annotation is therefore important not only for improving manual annotation but also for developing and evaluating automated approaches.

## 6 Discussion and outlook

Our findings highlight the importance of distinguishing two problems in cell-type annotation: identifying cell populations and assigning biological identities as labels. Recent methodological advances have improved the identification of cell populations through principled data integration [15] and statistical assessment of computationally identified clusters through methods such as ClusterDE [11]. However, even when cell populations can be reliably identified, assigning biological identities to these populations remains a distinct scientific problem. Unlike the identification of cell populations based on observed gene expression profiles, the assignment of biological identities requires connecting these profiles with existing biological knowledge.

Our classroom-based study provides an initial investigation of human subjectivity in cell-type annotation. However, it cannot establish the causal contributions of individual annotation decisions or the extent of annotation variability among practicing researchers. Future studies should involve more annotators, including practicing researchers, and more diverse biological samples. Controlled experimental designs could help disentangle the effects of marker gene selection and interpretation, annotation resolution, and prior expectations on annotation decisions.

An important open question is how to establish quantitative criteria for determining whether the available biological evidence supports a proposed cell-type label, at what annotation resolution, and with what uncertainty. Such criteria should also help determine when a cell type can be considered absent and when a cell population should remain unidentified. Developing these criteria requires going beyond benchmarking annotation agreement with existing reference annotations to evaluating the biological evidence underlying label assignments. Ultimately, reliable cell-type annotation requires not only statistical rigor in distinguishing cell populations but also scientific rigor in establishing their biological identities.

## 7 Data availability

The bone marrow dataset is accessible at https://cellxgene.cziscience.com/collections/26b5b4f6-828c-4791-b4a3-abb19e3b1952. The pancreas dataset is accessible at https://cellxgene.cziscience.com/collections/51544e44-293b-4c2b-8c26-560678423380. The processed student annotations, questionnaire responses, and the code used for analysis are accessible at Zenodo https://doi.org/10.5281/zenodo.17795761.

## 8 Acknowledgments

The authors appreciate the comments and feedback from the Junction of Statistics and Biology members (https://jsb-lab.org). We thank all participants of the UCLA STATS M254 course for their involvement in the cell-type annotation study. This research was reviewed and approved by the UCLA Institutional Review Board (IRB), and all participants provided informed consent.

## 11 Author contributions

Z.Z., X.G., and J.J.L. conceived and designed the study. Z.Z., C.J., S.Q., and W.B. performed the data analysis. Z.Z. and Z.R. conducted the AI-agent analysis. Z.Z., C.J., and J.J.L. interpreted the results and prepared the figures. Z.Z., C.J., Z.R., and J.J.L. drafted and revised the manuscript.

J.J.L. supervised the research and manuscript preparation. The M254 Students carried out the annotation tasks.

## 12 Authorship list for STATS M254 (Spring 2024, Winter 2025) Students

This is the list for student participants and their affiliation, ordered by last name. Jiachen Ai^1^, Ryan Barney^2^, Ronan Bennett^2^, Kristin Boulier^2^, Yihui Cen^3^, Alexander Flynn-Carroll^2^, Clara Frydman-Gani^2^, Greta Gerdes^2^, Yiqian Gu^4^, Daniel Guion^5^ [ORCID: 0000-0003-0647-6256], Feiyang Huang^1^, David Jin^6^, Gargi Kawachale^7^, Alison King^2^, Lena Krockenberger^2^, Calvin Lee^2^, Xinzhe Li^2^, Elyse Low^2^, Nabil Mohammed^2^, Katarina Pejcinovic^8^, Xinyue qie^1^, Katarina Reid^2^, Laila Sathe^9^, Jiahang Sha^3^, Sharon Tam^8^, Hannan Tamura^4^, Ahn Tran^2^, Thai Tran^2^, Emma Wade^2^, Andrew Wang^2^, Weijian Wang^2^, Zitian Wang^2^, Kyle Wu^1^, Richard Hu^2^, Hanbei Xiong^1^, Ziheng Zhang^1^, Yuxing Zhou^1^.

^1^ Department of Biostatistics, University of California, Los Angeles, CA, 90095

^2^ Bioinformatics Interdepartmental Program, University of California, Los Angeles, CA, 90095

^3^ Department of Biomathematics, University of California, Los Angeles, CA, 90095

^4^ Department of Molecular, Cell and Developmental Biology, University of California Los Angeles, Los Angeles, CA, 90095

^5^ Department of Chemistry and Biochemistry, University of California Los Angeles, Los Angeles, CA, 90095

^6^ Department of Computational Science, University of California Los Angeles, Los Angeles, CA, 90095

^7^ Department Computational and Systems Biology, University of California Los Angeles, Los Angeles, CA, 90095

^8^ Department of Bioengineering, University of California Los Angeles, Los Angeles, CA, 90095

^9^ Department of Human Genetics, University of California Los Angeles, Los Angeles, CA, 90095

