## Supplementary Materials for "When annotators disagree: the reliability of cell-type annotation in single-cell RNA-seq"

### Supplementary materials for 'How does human subjectivity affect the reliability of single-cell RNA-seq cell-type annotation?'

**8 Similarity between participants’ annotations 18**

**9 Associations between annotator characteristics and annotation agreement 18**

**10 Annotation agreement versus cell-type distinctness 20**

### 1 Table S1: Questionnaire

| **Question** |
| --- |
| 1. What is your highest degree? |
| 2. What area did you receive your highest degree? |
| 3. What degree are you currently pursuing? |
| 4. What is your current area of focus? |
| 5. How many peer-reviewed publications have you co-authored in any area? |
| 6. In your publication(s), did you perform any statistical analysis? |
| 7. In your publication(s), did you perform any genetic or genomic data analysis? |
| 8. In your publication(s), did you perform any single-cell data analysis? |
| 9. How many undergraduate-level courses in statistics/ quantitative data analysis have you taken? |
| 10. How many graduate-level courses in statistics/ quantitative data analysis have you taken? |
| 11. From 0 (low) to 5 (high), how familiar are you with single-cell data analysis before taking the course? |
| 12. From 0 to 5, how familiar are you with single-cell data analysis after taking the course? |
| 13. From 0 to 5, how much do you believe that single-cell RNA-seq can capture previously known cell types in a biological sample? |
| 14. From 0 to 5, how much do you believe in the reliability of Seurat, the single-cell analysis pipeline? |
| 15. From 0 to 5, how accurate do you believe your final project results are? |

**Table S1:** Questionnaire for participants.

### 2 Instructions of the cell-type annotation tasks for participants

#### Final Project

For this project, you are required to use Seurat version 5.0.3 in R. Please submit 1) your code, 2) Seurat objects that store the annotated cell type labels [see below for details], and 3) the Excel file with your answers to each question.

Note that you should make sure your submitted code can run without errors and reproduce the same results you submitted. Please use `set.seed(2024)` at the beginning of your code in R.

#### Part 1

In this part, you are given two UMI count matrices with genes as rows and cells as columns [first one: BoneMarrow_dataset1.rds; second one: BoneMarrow_dataset2.rds]. Both these datasets come from the human bone marrow tissue from a healthy donor, which is sequenced by 10X 5’ technology. Each dataset may contain some or all cell types in the following list (21 cell types in total):

- Classical monocyte cell
- Non-classical monocyte cell
- Plasmacytoid dendritic cell
- Dendritic cell
- Precursor B cell
- small pre-B-II cell
- Memory B cell
- Naive B cell
- CD16 natural killer cell
- Natural killer cell
- Plasma cell
- Macrophage cell
- Megakaryocyte cell
- Myeloid progenitor

- Erythroid progenitor
- Hematopoietic stem cell
- Lymphocyte cell
- CD8 T cell
- CD4 T cell
- Regulatory T cell
- Mucosal-associated invariant T cell

However, it is unknown how many and which cell types each of the two datasets contain. You need to determine which cell types exist at your discretion. Please use the Seurat pipeline and search for cell type marker genes to manually annotate the cell types for each dataset separately. You may search online for databases or relevant literature for cell type marker genes if needed.

Additionally, please answer the following questions and fill out the Excel file with your answers.

1. (1) What functions in Seurat did you use to annotate cell types? Use Y for Yes, and N for No to indicate this in the Excel sheets Part1-Dataset1-Q1 and Part1-Dataset2-Q1. (2) Please record the parameter values you tried for each function in the Excel sheets Part1-Dataset1-Q1 and Part1-Dataset2-Q1 as well. Note that the Excel sheet lists the parameters you are allowed to change for each function. You could try any legit values for most parameters, but for a few parameters, you can only try certain values. If you only used the default values without tuning or you didn't use the function, fill out NA.

2. What are the parameter values for each function you decided to use for your final cell type annotations? Fill out them in the sheets Part1-Dataset1-Q2 and Part1-Dataset2-Q2. [See hint 1: you should choose one way for normalization. (If you choose sctransform, then you should not use ScaleData() and FindVariableFeatures().)]

3. What cell type marker genes did you use in your attempt to identify each cell type? List the marker genes in the sheets Part1-Q3. Please use Ensembl IDs as marker gene names [for example, ENSG00000203747].

4. What are your final annotation results? Please add your annotated cell type label for each cell to the submitted Seurat objects as a part of the `seurat.obj@meta.data`, named `cell_type`. And please use exactly the same cell type name listed above as your cell type labels.

#### Part 2

In the second part, you are given one UMI count matrix with genes as rows and cells as columns [Pancreas.rds]. The dataset comes from the healthy donor's pancreas tissue. The human pancreas dataset usually contains pancreatic polypeptide (PP) and alpha cells, which we are interested in. Please use the Seurat pipeline and search for cell type marker genes to manually annotate these two cell types if they exist. You may search online for databases or relevant literature for cell type marker genes if needed. Additionally, please answer the following questions and fill out the Excel file with your answers.

1. 1) What functions in Seurat did you use to annotate cell types? Use Y for Yes, and N for No to indicate this in the Excel sheet Part2-Q1. 2) Please record the parameter values you have tried for each function in the sheet Excel sheet Part2-Q1 as well. Note that the Excel sheet lists the parameters you are allowed to change for each function. You could try any legit values for most parameters, but for a few parameters, you could only try certain values. If you only used the default values without tuning or you did not use the function, fill out NA.

2. What are the parameter values for each function you decided to use for your final cell type annotations? Fill out them in the sheets Part2-Q2. [See hint 1: you should choose one way for normalization. (If you choose sctransform, then you should not use ScaleData() and FindVariableFeatures().)]

3. What cell type marker genes did you use in your attempt to identify PP and alpha cells? List the marker genes in the sheet Part2-Q3. Please use the Ensembl IDs as the gene names.

4. What are your final annotation results? Please make sure that you add your annotated cell type label to each cell in the submitted Seurat objects as a part of the seurat.obj@meta.data, named ’cell_type’. For PP cells and alpha cells you find, please use ‘PP’ and ’alpha’ as their cell type labels. For cells that you think are neither PP nor alpha cells, use NA as their cell type labels.

5. If PP cell or/and alpha cell exists, can you find new marker genes besides what you used to annotate the cell types? Fill your answers in the sheet Part2-Q5. If you did not find PP/alpha cells, or you don’t think there are any additional cell type marker genes, please fill out NA in the sheet.

### 3 Datasets

#### 3.1 Bone marrow dataset

The first dataset we used is a bone marrow dataset [1]. It was sequenced from the bone marrow tissue of one healthy donor (PT15) by the 10X Chromium technology and included 21 annotated cell types (it can be accessed in https://cellxgene.cziscience.com/collections/26b5b4f6-828c-4791-b4a3-abb19e3b1952). It comprised 9,259 cells and 26,832 genes. We downsampled this dataset to create three variant datasets, each containing a different number of cell types. Each participant was randomly assigned two of these variants. Because all variants were accompanied by the same list of potentially existing cell types, this design allowed us to examine how prior expectations about existing cell types influence annotation decisions.

#### 3.2 Pancreas dataset

The second dataset is a pancreas dataset [2]. It was sequenced from the pancreas tissue of one healthy donor (HPAP024) by the 10X Chromium technology and also had cell-type labels available

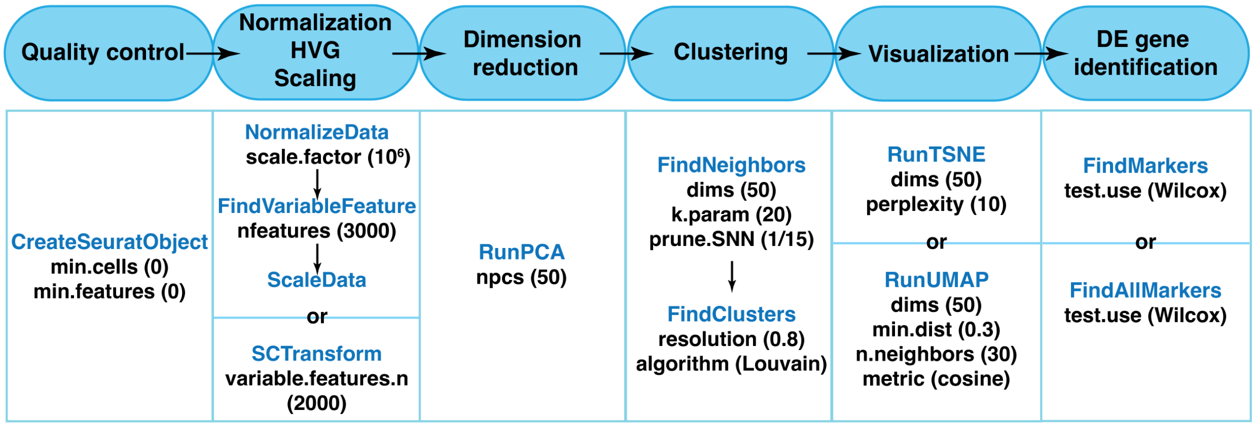

**Figure S1: The cell-type annotation pipeline of Seurat V5 used by participants.** The blue oval boxes show the steps in the Seurat V5 cell-type annotation pipeline. HVG refers to the highly variable gene identification procedure. DE genes refer to the differentially expressed genes. The blue square box below shows the functions and parameters in Seurat V5 that the participants can choose or tune. The Seurat functions participants could choose to use are indicated in blue; tunable parameters for each function are shown in black; default values for each parameter are written in parentheses.

(it is publicly available in https://cellxgene.cziscience.com/collections/51544e44-293b-4c2b-8c26-560678423380). It comprised 1,884 cells and 26,099 genes. We downsampled this dataset to create two variant datasets, differing in whether two rare cell types, pancreatic polypeptide (PP) cells and alpha cells, were included. Each participant was randomly assigned one of the two variants. Having participants focus only on annotating these two rare cell types, the variants were designed to examine how the tendency to search for rare cell types influences annotation decisions.

### 4 Study Design

Each participant was instructed to complete (1) three cell-type annotation analysis tasks and (2) an educational and research background questionnaire. Throughout this manuscript, the terms “students” and “participants” are used interchangeably. Each participant was asked to perform the cell-type annotation task on three variant datasets (two from the bone marrow dataset and one from the pancreas dataset). Participants were required to annotate cell types using the three provided UMI count matrices, with cell barcodes anonymized using generic labels (e.g., cell 1, cell 2, etc.) to prevent information sharing across students. To ensure meaningful comparisons, participants followed a prescribed Seurat v5 annotation workflow, while independently choosing among the permitted functions and tuning their parameters, as shown in Figure S1. They also freely selected reference marker genes from published literature or databases.

After their analysis, participants were required to submit the following results for each dataset:

– annotated labels for all cells in the dataset;

- a record of all parameter values tuned and the final parameter values chosen for each function in the pipeline;

- the reference marker genes used for cell-type annotation.

Exact instructions for the annotation tasks are provided in the *Supplemental Material Section 2*.

#### 4.1 Cell-type annotation tasks 1–2: bone marrow datasets

For the first two cell-type annotation tasks, participants were asked to annotate two variants of the original bone marrow datasets. We split the original bone marrow dataset into three parts and subset cell types to obtain three variants: (1) **bone marrow (BM) complete dataset**, comprising 3,093 cells representing all 21 annotated cell types; (2) **bone marrow (BM) partial 1 dataset**, a subset of 2,982 cells with seven cell types removed; and (3) **bone marrow (BM) partial 2 dataset**, a subset of 3,184 cells with a different set of six cell types removed. These datasets are illustrated in Figure S2a–b, with the cell types excluded from the BM partial datasets highlighted by colored dashed circles in Figure S2a and the legend. To minimize information sharing, we independently sampled 90% of the cells from the corresponding dataset variant for each participant.

For task 1, each participant received a downsampled BM complete dataset. For task 2, participants were randomly assigned either a downsampled BM partial 1 or 2 dataset. A brief illustration of this data assignment is shown in Figure S2d.

For both tasks, participants were provided with the same list of all 21 cell types from the original dataset. They were informed that some cell types might be absent but were not told which ones were missing in their assigned datasets. Because the two BM partial variants were created by selectively removing certain cell types, this design allowed us to investigate the confirmation bias in cell-type annotation, particularly in cases where the actual number of cell types was smaller than expected.

#### 4.2 Cell-type annotation tasks 3: pancreas dataset

For the third cell-type annotation task, participants were asked to annotate one pancreas dataset. We generated two variants: (1) **pancreas complete dataset** in which all 14 cell types were retained (1,884 cells and 26,099 genes), and (2) **pancreas partial dataset** in which two rare cell types, pancreatic polypeptide (PP) and alpha cells, were removed (1,784 cells and 26,099 genes). These variants are illustrated in Figure S2c. Participants were randomly assigned to annotate one of these two datasets (Figure S2d), without being informed whether their dataset actually contained PP or alpha cells. We also randomly sampled 90% of the cells from each variant before distributing them to participants to avoid information sharing among participants.

For this task 3, participants were instructed to focus on identifying two rare cell types: PP cells and alpha cells, a scenario common in practice when analysts aim to detect rare cell types. It enabled us to assess confirmation bias—specifically, whether focusing on rare cell types increases the likelihood of false identification.

#### 4.3 Questionnaire

In addition to the three cell-type annotation tasks, participants were asked to complete a background questionnaire. The questionnaire was designed to capture key aspects of each participant's educational and research background across three main dimensions: (1) educational background, including majors, degrees, and courses taken; (2) research background, including publications and data analyses performed in the publications; and (3) self-assessment of familiarity with scRNA-seq analysis, including confidence in interpreting results. A summary of the questionnaire items is provided in Table S1.

#### 4.4 Participant recruitment

For this study, we obtained IRB approval and recruited graduate students enrolled in UCLA STATS M254 (cross-listed as BIOINFO 223), an advanced course on statistics and scRNA-seq analysis offered in Spring 2024 and Winter 2025. Participation in the study was entirely voluntary and had no impact on their course grades. Informed consent was obtained from all participants, including explicit permission to use their annotation results and questionnaire responses for research purposes.

Of the 37 students, 29 provided usable cell-type annotations for all three tasks. Five further students provided usable annotations for only some tasks, and three provided none. As a result, we analyzed results from 33 participants for task 1, 31 for task 2, and 32 for task 3.

#### 4.5 Label and partition agreement metrics

We quantified agreement between two sets of cell-type annotations using two complementary metrics: label agreement, which measures consistency in assigned biological identities, and partition agreement, which measures consistency in cell grouping irrespective of label names. Depending on whether the comparison is between an annotator and the reference or between two annotators, we refer to these metrics as *reference label agreement*, *reference partition agreement*, *inter-annotator label agreement*, and *inter-annotator partition agreement*. Because participants received independently sampled cell subsets and performed their own quality control, all agreement metrics were calculated using only the overlapping cells between the two sets of annotations being compared.

Let $\ell_i(c)$ denote the label assigned to cell $c$ by annotator $i$, with $\ell_0(c) = r(c)$ denoting the reference label. For each bone marrow task, agreement was evaluated separately at fine-grained and coarse-grained resolutions. Let $g(\cdot)$ denote the mapping from fine-grained cell-type labels to

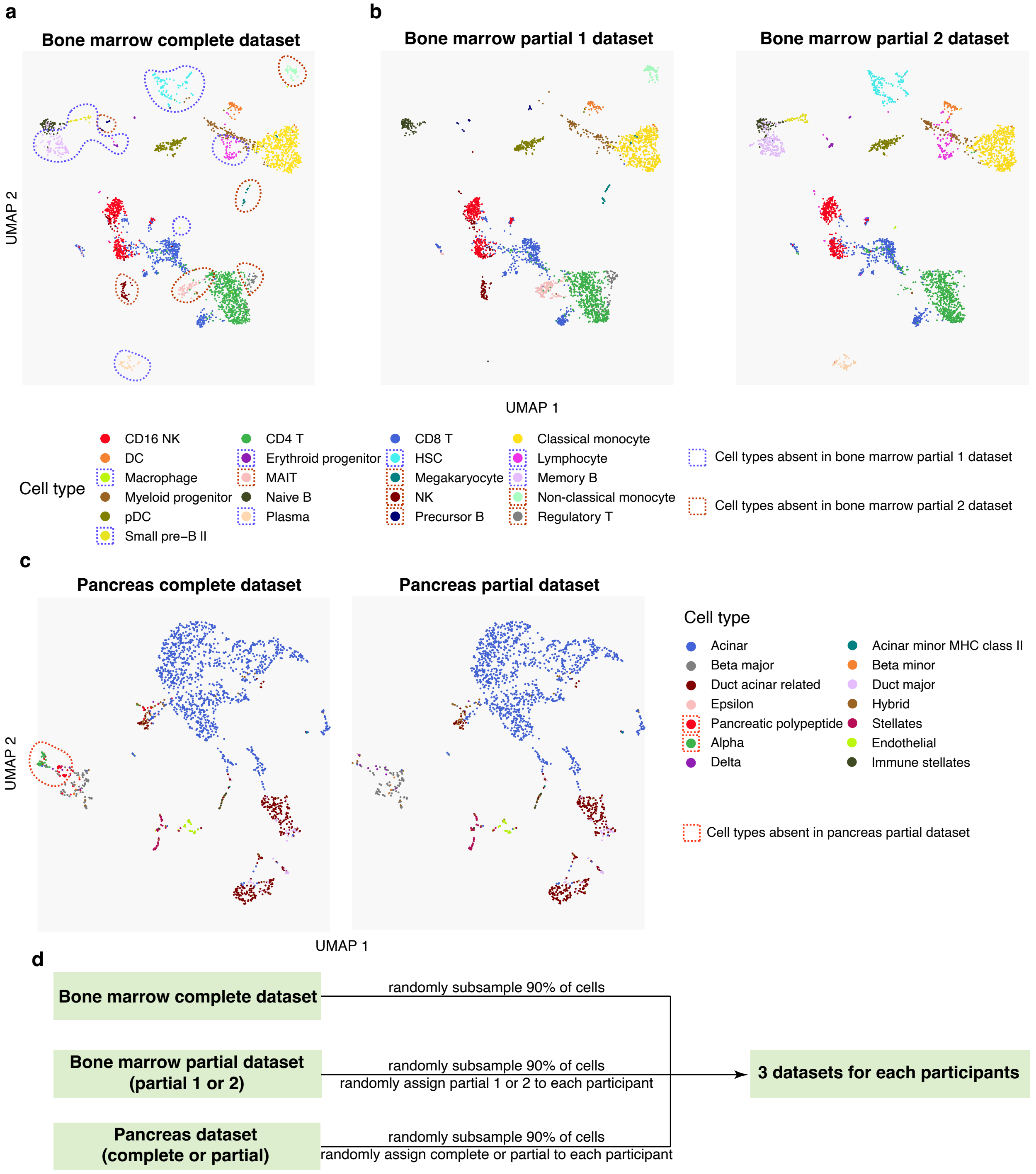

**Figure S2: Datasets and study design.** **a** The bone marrow complete dataset with complete 21 cell types from [1]. **b** Two variants of the bone marrow partial datasets, each with specific cell types removed (indicated by colored dashed contours in **a** and colored dashed squares in the legend). **c** Two variants of the pancreas dataset [2]. The pancreas complete dataset contains all cell types, whereas the partial dataset excludes both pancreatic polypeptide (PP) and alpha cells, indicated by red dashed contour and squares. For the pancreas datasets, participants were specifically instructed to annotate only PP and alpha cells. **d** For each participant, each of their three assigned datasets contained 90% of cells randomly sampled from the corresponding dataset, with each participant randomly assigned one of the two bone marrow partial datasets and one of the two pancreas datasets.

coarse-grained lineage labels (Table S2), and define

$$\ell_i^{\text{fine}}(c) = \ell_i(c), \qquad \ell_i^{\text{coarse}}(c) = g(\ell_i(c)).$$

**Label agreement.** Let $C_i$ be the set of cells assigned a biological label by annotator $i$ after quality control, excluding cells labelled as unidentified, and let $C_{ij} = C_i \cap C_j$ be the set of cells with biological labels in both annotations. Label agreement at resolution $s \in \{\text{fine}, \text{coarse}\}$ is defined as

$$A_{ij}^s = \frac{1}{|C_{ij}|} \sum_{c \in C_{ij}} \mathbb{1}\{\ell_i^s(c) = \ell_j^s(c)\}, \tag{4.1}$$

where $\mathbb{1}\{\cdot\}$ equals 1 if the condition holds and 0 otherwise. Reference label agreement is given by $A_{i0}^s$, whereas inter-annotator label agreement is given by $A_{ij}^s$ for distinct annotators $i, j > 0$. For example, assigning CD4 T cell and CD8 T cell labels to the same cell constitutes disagreement at fine-grained resolution but agreement at coarse-grained resolution.

**Partition agreement.** Let $C_i'$ be the set of cells retained and labelled by annotator $i$, including cells labelled as unidentified, and let $C_{ij}' = C_i' \cap C_j'$. At resolution $s \in \{\text{fine}, \text{coarse}\}$, let $U_i^s$ and $U_j^s$ be the partitions of $C_{ij}'$ defined by $\ell_i^s(c)$ and $\ell_j^s(c)$, respectively, with unidentified labels retained as separate groups. Partition agreement is quantified using the adjusted Rand index (ARI):

$$R_{ij}^s = \text{ARI}(U_i^s, U_j^s). \tag{4.2}$$

Reference partition agreement is given by $R_{i0}^s$, whereas inter-annotator partition agreement is given by $R_{ij}^s$ for distinct annotators $i, j > 0$.

**Mapping between annotation resolutions.** For the bone marrow tasks, the 21 fine-grained reference cell types were grouped into nine coarse-grained lineages (Table S2). Participant-assigned labels outside the 21 reference cell types were mapped to their corresponding lineages whenever applicable (e.g., “B cells” to B cell and “gamma delta T cells” to T cell). Neutrophils, basophils, eosinophils, and mast cells were assigned to a granulocyte lineage, which was absent from the reference annotation. Consequently, labels outside the 21 reference cell types never agree with the reference at fine-grained resolution, but may agree at coarse-grained resolution if they belong to the same lineage. For the pancreas task, only one annotation resolution was used.

### 5 Original reference annotation procedures

Participants in our study used a common Seurat v5 workflow, explored analytical parameter settings, and manually assigned cell-type identities based on marker-gene evidence. Both original studies also employed Seurat-based clustering and marker information. However, the bone marrow study additionally incorporated multi-sample Harmony correction and automated annotation

| Coarse-grained label (lineage) | Fine-grained labels (cell types) |
| --- | --- |
| T cell | CD4 T cell; CD8 T cell; regulatory T cell; mucosal-associated invariant T cell |
| NK cell | Natural killer cell; CD16 natural killer cell |
| B cell | Naive B cell; memory B cell; precursor B cell; small pre-B-II cell |
| Plasma cell | Plasma cell |
| Monocyte/macrophage | Classical monocyte cell; non-classical monocyte cell; macrophage cell |
| Dendritic cell | Dendritic cell; plasmacytoid dendritic cell |
| Erythroid/megakaryocyte | Erythroid progenitor; megakaryocyte cell |
| Stem/progenitor | Hematopoietic stem cell; myeloid progenitor |
| Cycling lymphocyte | Lymphocyte cell |

**Table S2:** Mapping of the 21 fine-grained reference cell types to the nine coarse-grained lineages used for the bone marrow tasks.

tools, whereas the pancreas study employed Garnett classification, TooManyCells clustering, and external reference-based validation. The original studies also analyzed substantially larger, multi-donor datasets, in contrast to the selected datasets provided to participants.

**Bone marrow.** The original study by Strati et al. analyzed 92,676 cells from 22 individuals [1]. Following quality control and doublet removal, the authors used Seurat v4.1.0 for log-normalization and selected 3,000 highly variable genes, excluding T-cell receptor and immunoglobulin genes. The first 100 principal components were corrected for batch effects using Harmony, followed by Louvain clustering at resolution 0.4, yielding 26 clusters. Cluster-specific differentially expressed genes were identified using Seurat’s `FindMarkers` function. Cell-type and cell-state annotations were determined by integrating canonical marker-gene expression, differential expression, and predictions from two automated approaches: Seurat-based label transfer from a previously analyzed CITE-seq bone marrow reference and CellTypist.

**Pancreas.** The original study by Fasolino et al. analyzed 69,645 cells from 24 donors [2]. After quality control and doublet removal, the authors performed log-normalization, selected 2,000 highly variable genes, and applied Seurat-based clustering using 26 principal components and a resolution of 1.2, yielding 49 clusters. Cell-type classification was performed using Garnett, trained on a curated marker file covering 17 cell types. The authors additionally used TooManyCells for hierarchical clustering and visualization of cellular populations. Cell-type assignments were evaluated using canonical marker-gene expression and label transfer from an independent pancreatic single-nucleus RNA-seq dataset. The authors also reported that some rare or transcriptionally similar populations, including delta, PP, and epsilon cells, were not clearly separated by the initial Seurat clustering.

### 6 Mixed-effects models

#### 6.1 Binomial mixed-effects model for marker-gene-number impact

We used four binomial mixed-effects models, fitted separately for each bone marrow task and annotation resolution. Let $Y_{it}$ denote the number of reference cells of type $t$ correctly annotated by participant $i$, and $N_{it}$ the number of reference cells of type $t$ in participant $i$'s dataset. We specified

$$
\begin{aligned}
Y_{it} \mid p_{it} &\sim \mathrm{Binomial}(N_{it}, p_{it}), \\
\mathrm{logit}(p_{it}) &= \eta_{it} + u_i + v_t + w_{it}, \\
u_i &\sim N(0, \sigma_u^2), \\
v_t &\sim N(0, \sigma_v^2), \\
w_{it} &\sim N(0, \sigma_w^2),
\end{aligned}
\tag{6.1}
$$

where $u_i$, $v_t$, and $w_{it}$ represent participant-, cell-type-, and observation (participant by cell-type)-level random effects, respectively.

Let $T_{it}$, $H_{it}$, and $O_{it}$ denote the numbers of total, high-quality, and other markers selected, with $T_{it} = H_{it} + O_{it}$. We further defined $S_{it} = 10H_{it}/T_{it}$ as the proportion of reference-supported markers in units of 10 percentage points.

Reference-supported markers were defined by a differential expression test on the reference annotation. The test used the cells given to the participants, labelled with the reference cell types. For each marker gene that a participant listed for a cell type, we compared the expression of that gene in the reference cells of that cell type with its expression in all other cells, using the Wilcoxon rank-sum test (Seurat `FindMarkers`, with `logfc.threshold = 0` and `min.pct = 0` so that every listed gene was tested). A marker was called reference-supported if the gene was upregulated in that cell type with an average $\log_2$ fold change above 0.25 and a Bonferroni-adjusted p-value below 0.05, where the Bonferroni correction was over all genes in the dataset. For cell types with fewer than 20 reference cells, which applied only to macrophages (8 cells), the test has too little power, and a marker was instead called high-quality if its average $\log_2$ fold change was above 0.25 and the gene was detected in a larger proportion of that cell type's cells than of the other cells. All remaining listed markers, including entries that were not valid human Ensembl gene identifiers present in the data, were counted as other markers.

We considered four specifications for the fixed effects:

$$
\begin{aligned}
\text{Total marker count:} \quad & \eta_{it} = \beta_0 + \beta_T \log_2(1 + T_{it}), \\
\text{Reference-supported marker count:} \quad & \eta_{it} = \beta_0 + \beta_H \log_2(1 + H_{it}), \\
\text{Reference-supported and other marker count:} \quad & \eta_{it} = \beta_0 + \beta_H \log_2(1 + H_{it}) + \beta_O \log_2(1 + O_{it}), \\
\text{Reference-supported marker proportion and total count:} \quad & \eta_{it} = \beta_0 + \beta_S S_{it} + \beta_T \log_2(1 + T_{it}),
\end{aligned}
\tag{6.2}
$$

Each specification was fitted separately, so coefficients with the same symbol need not have the same estimate across models.

#### 6.2 Poisson mixed-effects model for comparison between pancreas targeting search and bone marrow broad search

We used a Poisson mixed-effects model to compare the number of cells assigned absent-type labels between the targeted pancreas and bone marrow tasks:

$$
\begin{aligned}
Y_{it} \mid u_i, w_{it} &\sim \mathrm{Poisson}(\mu_{it}), \\
\log(\mu_{it}) &= \log(N_{it} q_t) + \beta_0 + \beta_1 T_{it} + \beta_2 d_t + u_i + w_{it}, \\
u_i &\sim N(0, \sigma_u^2), \\
w_{it} &\sim N(0, \sigma_w^2).
\end{aligned}
\tag{6.3}
$$

Here, $Y_{it}$ is the number of cells assigned to an absent cell type $t$ by participant $i$, and $N_{it}$ is the total number of cells retained and labelled by participant $i$ in the corresponding task. The proportion $q_t$ is the reference abundance of cell type $t$, calculated from the averaged reference cells in datasets where the type was present. The offset $\log(N_{it} q_t)$ accounts for differences in dataset size and cell-type rarity. The indicator $T_{it}$ equals 1 for targeted pancreas annotation and 0 for the broader bone marrow annotation (Task 2). To account for cell-type identification difficulty, $d_t$ is defined as the mean true positive rate across participants when cell type $t$ was present, with each participant’s true positive rate calculated as the proportion of evaluated reference cells of type $t$ assigned the corresponding label. Both $q_t$ and $d_t$ were estimated using bone marrow Task 1 with complete bone marrow cell types and the pancreas datasets containing PP and alpha cells. The random effects $u_i$ and $w_{it}$ account for within-participant dependence and observation-level overdispersion, respectively.

### 7 Comparison with the automated annotation methods

Both automated methods were applied to the data assigned to individual participants and scored with the same procedure as the participants’ submissions: the proportion of cells whose label agrees with the reference annotation, at the fine-grained (21 cell types) and coarse-grained (9 lineages) level, separately for bone marrow task 1 and task 2.

#### 7.1 SingleR

We used SingleR (version 2.4.1) [3] with two single-cell references.

##### 7.1.1 Same-atlas reference

The first reference consists of the other healthy donors of the atlas from which the participants’ bone marrow cells were sampled [2]. The donor who provided the participants’ cells was excluded, leaving 23,671 cells from 4 donors. This reference uses the same cell-type names as the reference annotation, so no label mapping was needed.

##### 7.1.2 Independent reference

The second reference is an independent single-cell bone marrow atlas [4]: 66,613 bone marrow cells from 17 healthy donors, containing datasets from four studies, with cell-type labels harmonised across studies by CellHint. Its 38 cell types were mapped onto the names issued to the participants: 29 types were mapped onto 19 of the 21 issued names, and 9 types without an issued counterpart (for example neutrophils, mast cells and gamma-delta T cells) kept their own name and were assigned to a lineage only, so they can agree with the reference annotation at the coarse-grained but not at the fine-grained level. This atlas has no macrophage and no cycling-lymphocyte label, so these two issued cell types cannot be predicted with it.

#### 7.2 Biomni

##### 7.2.1 Design

We ran Biomni (version 0.0.8) [5] with the same instructions we gave to the participants. Ten participants were drawn at random with a fixed seed, five from each assignment group, and one run was performed on each participant’s data because of the cost. The agent received exactly the files the participant received: the project instructions, the blank answer sheet, and that participant’s two bone marrow datasets and pancreas dataset. The files containing the reference labels were never given to the agent. The prompt only asked the agent to complete the project described in the instructions and to save the requested files in a submission folder. The agent had R with Seurat 5.0.3, as the participants did, in its own environment. Submitted objects were evaluated with the same functions as the participants’ submissions.

##### 7.2.2 The released Biomni had to be modified for Opus 5.5

Biomni 0.0.8 was written for earlier Claude models. With Claude Opus 5.5, the unmodified release failed at the first request. We made four modifications, each addressing one observed failure (Table S3). None of them changes the task, the instructions to the agent about the analysis, the tools available to the agent, or the evaluation.

| | Problem observed with the released version | Modification |
|---|---|---|
| 1 | Biomni always sends a sampling temperature (0.7). Claude Opus 5.5 rejects requests that set a temperature. | The temperature is not sent. The output limit was raised from 8,192 to 16,000 tokens, because for this model the limit also covers the model’s internal reasoning. |
| 2 | Biomni returns the output of executed code to the model as an assistant message. Current Claude models reject a conversation that ends with an assistant message. | Code output is returned as a user message. If a conversation would still end with an assistant message, a user message “Continue.” is added to that request. |
| 3 | Biomni is meant to stop after two responses that lack the required tags, but its counter searches for a message that it never produces, so the stop never occurs. | The counter was corrected so that the intended stop takes effect. |
| 4 | The system prompt and the correction message require the model to write out its “thinking and reasoning” at every step. Claude Opus 5.5 declined such requests. | This wording was replaced by “briefly state what you will do next” in the system prompt and removed from the correction message. |

**Table S3:** Modifications made to Biomni 0.0.8 to run it with Claude Opus 5.5.

All ten runs completed and submitted annotations and a filled answer sheet (21 to 80 minutes and 4.66 to 7.91 US dollars per run). In four of the six runs the agent used `FindSubCluster`, a function that was not among those listed for the participants.

##### 7.2.3 Unmodified Biomni with Claude Haiku 4.5

We also ran the released Biomni version without any modification. Its default model, Claude Sonnet 4.5, and the Claude Opus 4.5 were both phased out and no longer available to our API. Claude Haiku 4.5 was the only available Claude model that the unmodified release could call. It accepts the temperature setting and code output sent as assistant messages. We therefore ran unmodified Biomni 0.0.8 with Claude Haiku 4.5 on the same ten participants’ data, with the same prompt, files and software environment.

Every run ended with a message stating that the project was complete, but only four of the ten runs submitted annotated objects. In some runs, the analysis code stopped with errors or was never executed. The three runs with annotations were evaluated as above, with the agent’s cell-type names harmonised by the same rules as the participants’ names. The Haiku 4.5 results are therefore based on four runs.

##### 7.2.4 Examination of Biomni’s execution

Biomni has no dedicated cell-annotation algorithm. It is a general-purpose agent in which a language model reads the task, writes code, executes it, reads the output and repeats until it declares the task complete. Each run produces a complete record of the model’s messages, the executed code and its output. We examined this record and the submitted files for all twelve runs (six cell sets, each run once with Claude Opus 5.5 and once with Claude Haiku 4.5). In every run the agent received the same guidance document, datasets and answer sheet as the participants, and no reference atlas or external annotation resource.

**Claude Opus 5.5.** All six runs completed and submitted annotated objects, code and a filled answer sheet (24–37 model calls and 21–80 minutes per run). In every run the agent followed the Seurat workflow described in the guidance: normalisation, selection of 2,000 variable genes, scaling, principal component analysis, graph-based clustering, UMAP and differential expression between clusters. It converted Ensembl gene identifiers to gene symbols with the `org.Hs.eg.db` package, and assigned a name to each cluster from the cluster markers and the average expression of canonical marker genes. It used no reference-based annotation method and none of Biomni’s built-in annotation tools. We identified only one issues:

- **Function outside the guidance.** In four of the six runs the agent used `FindSubCluster` to split a cluster further (for example, to separate naive from memory B cells). This function is not among those listed in the guidance given to participants.

**Claude Haiku 4.5.** All ten runs ended with a message stating that the project was complete, but only four submitted annotated objects. Examination of the execution logs and submitted files revealed the following problems:

- **Incorrect gene identifier conversion (two runs).** The agent generated Ensembl identifiers from its own recall rather than using an annotation resource. In one run, all 62 Ensembl identifier–gene symbol pairs were incorrect. In the other run, several identifiers were incorrect, and the agent also misread a cluster identifier. The latter run achieved fine-grained reference label agreement of approximately 3% and 9% in the two bone marrow tasks and assigned 163 cells to PP cells, none of which matched the reference label.

- **Largely incorrect cluster names (one run).** The submission followed the required format, but most cluster names did not match the reference (fine-grained reference label agreement of 0.0% in Task 2). In the pancreas dataset, which contained neither target cell type, 94 cells were labelled PP and 199 alpha.

- **Departure from the guidance (two runs).** In one run, the agent merged the two bone marrow datasets, integrated them with Harmony, and annotated them jointly, although neither merging nor integration was permitted by the guidance. It labelled the pancreas cells with general cell types instead of the requested categories and submitted no code. In another run, the agent did not read the guidance document and independently formulated a batch correction task involving Harmony. It produced no bone marrow annotations and labelled all pancreas clusters as endocrine cells.

- **Unresolved execution errors (five runs).** In one run, the R scripts stopped with errors before saving their results. In two other runs, the agent switched from R to Python and attempted to use `scanpy`, which was not installed; one of these runs installed the package but still produced no annotated object. In another run, the agent incorrectly assumed that R objects persisted across separate R sessions, resulting in repeated execution errors. In the remaining run, the agent did not read the guidance document, and all seven code execution attempts failed because they referenced a nonexistent directory.

- **Fabricated execution outputs.** In two of the newly evaluated runs, the agent generated textual descriptions of computational outputs that were not supported by actual code execution, including cell counts and analysis results. More generally, all six runs that failed to submit annotated objects nevertheless reported the project as complete.

These observations highlight the discrepancy between self-reported task completion and actual task execution. The agent frequently failed to resolve execution errors or verify that the required output files had been generated. The released version of Biomni includes no independent verification step to confirm that the requested deliverables have been produced.

### 8 Similarity between participants’ annotations

Participants from the same academic quarter may share similar learning experiences or influence one another through discussions, potentially leading to more similar analytical choices and cell-type annotations. To examine this possibility, we compared pairs of participants from the same versus different academic quarters in terms of their annotation similarity, marker-gene selections, and Seurat parameter choices. Heatmaps of pairwise annotation similarity, measured by the adjusted Rand index (ARI), reveal substantial variability among participants in both bone marrow tasks, with no apparent grouping of participants by academic quarter (Figure S3). Consistent with this visual observation, participants from the same quarter did not exhibit significantly greater similarity in their annotations (Task 1: $P = 0.34$; Task 2: $P = 0.07$), marker-list overlap ($P = 0.54$), or parameter choices (Task 1: $P = 0.30$; Task 2: $P = 0.10$), based on permutation tests (Figure S4). Together, these results provide no statistically significant evidence of greater within-quarter similarity in annotation outcomes or analytical choices.

### 9 Associations between annotator characteristics and annotation agreement

We examined whether annotation agreement was associated with participants’ backgrounds and their analytical choices in the Seurat workflow. Participant characteristics were obtained from questionnaires, while analytical choices were summarized by whether participants explored multiple parameter values for each Seurat function and whether their final parameter settings differed

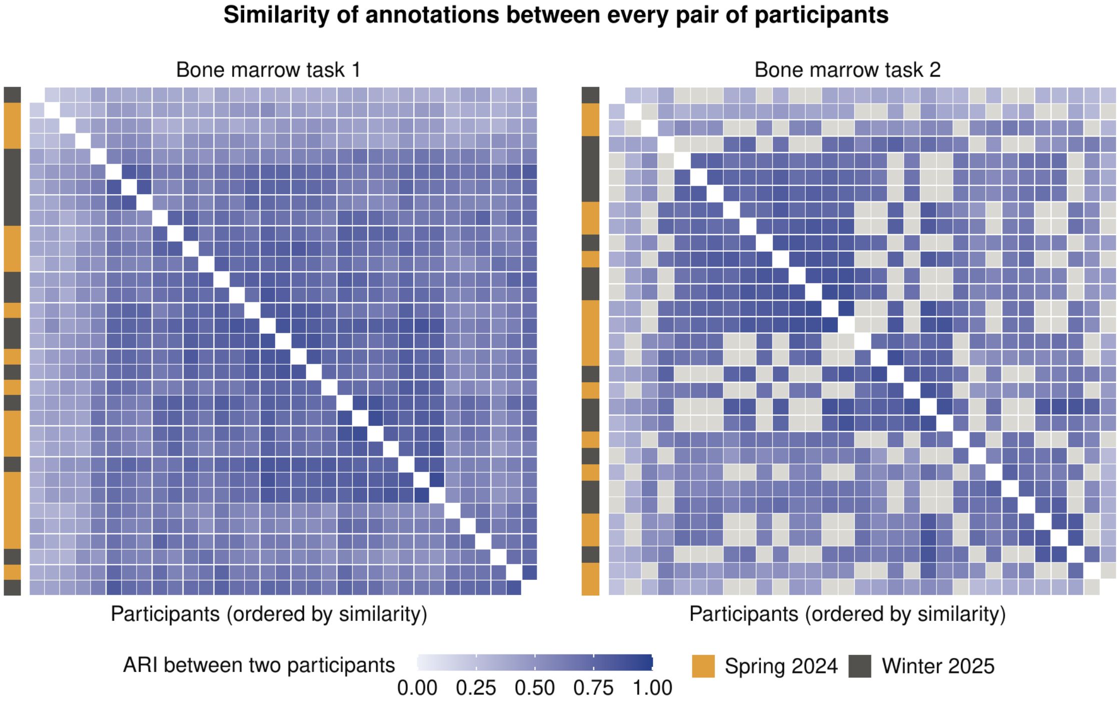

**Figure S3: Pairwise agreement between participants’ cell-type annotations in the two bone marrow tasks. Each heatmap shows the adjusted Rand index (ARI) between every pair of participants, calculated on their commonly annotated cells.** Participants are ordered by annotation similarity within each task. Darker blue indicates higher agreement, gray indicates unavailable ARI values, and diagonal entries are omitted. The color bars on the left indicate participants’ course cohorts (Spring 2024 or Winter 2025).

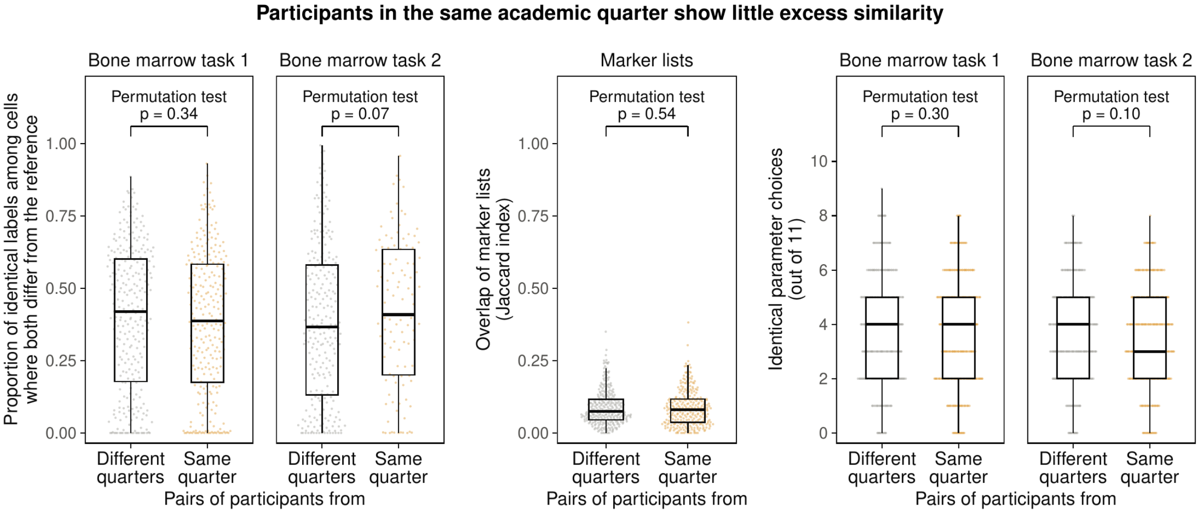

**Figure S4: Comparison of annotation agreement, marker-list overlap, and Seurat parameter choices between participant pairs from the same or different academic quarters. P-values were obtained from permutation tests.**

from the defaults. Associations were assessed separately for each bone marrow task at fine-grained and coarser annotation resolutions. We selected nonparametric statistical tests according to the characteristics of each variable. For categorical variables with more than two groups, such as highest degree, current degree programme, and degree area, we used Kruskal–Wallis tests to compare annotation agreement across groups, reporting $\epsilon^2$ as the effect size. For quantitative or ordinal variables, including the number of publications, statistics courses taken, and self-reported familiarity and confidence scores, we used Spearman rank correlations to assess monotonic associations, reporting Spearman’s $\rho$. For binary variables, including prior publication experience in specific research areas, whether participants explored multiple parameter values for a Seurat function, and whether their final parameter choices differed from the defaults, we used Wilcoxon rank-sum tests to compare annotation agreement between groups, reporting rank-biserial correlations as effect sizes. The effect estimates, unadjusted and adjusted $P$-values, and corresponding sample sizes are provided in Tables S4–S6 and Figure S5.

### 10 Annotation agreement versus cell-type distinctness

We estimated cell-type distinctness using approximate silhouette widths in a space defined by 50 principal components. At the cell-type level, we calculated the mean silhouette width for each reference cell type. For each participant and reference cell type, we calculated the proportion of evaluated cells of that type assigned the corresponding reference label, then took the median across participants. We examined the association between mean silhouette width and median reference label agreement separately for the 21 fine-grained cell types and the nine coarse-grained lineages in each bone marrow task (Figure S6). Spearman correlations were positive at coarse-grained resolution (Task 1: $\rho = 0.49$, $P = 0.19$; Task 2: $\rho = 0.70$, $P = 0.043$) and smaller at fine-grained resolution (Task 1: $\rho = 0.34$, $P = 0.14$; Task 2: $\rho = 0.44$, $P = 0.048$).

At the individual-cell level, we restricted the analysis to cells with fine-grained labels from at least five participants. For each cell, we calculated the proportion of participants who assigned it a label that matched its reference label, among those who labelled that cell. We grouped cells into deciles by silhouette width within each task to visualize the distribution of reference label agreement (Figure S7). Cell-level reference label agreement was positively correlated with silhouette width in both tasks (Task 1: $\rho = 0.45$, $P < 0.001$; Task 2: $\rho = 0.42$, $P < 0.001$).

In the pancreas dataset, PP and alpha cells had comparable reference cell counts (47 and 53, respectively), but PP cells had lower silhouette widths (Figure S8). Among participants assigned datasets containing both types, median recall was lower for PP cells than for alpha cells. The paired difference was not statistically significant (Wilcoxon signed-rank test, $P = 0.16$).

**Table S4: Participant background characteristics and annotation agreement.**

| Characteristic | Effect | $n_1$ | $n_2$ | Bone marrow task 1 | | Bone marrow task 2 | |
|---|---|---|---|---|---|---|---|
| | | | | Fine-grained | Coarser | Fine-grained | Coarser |
| Highest degree | $\epsilon^2$ | 31 | 29 | 0.15 (0.032; 0.56) | 0.11 (0.068; 0.56) | 0.11 (0.073; 0.56) | 0.06 (0.204; 0.56) |
| Current degree programme | $\epsilon^2$ | 32 | 30 | 0.00 (0.774; 0.88) | 0.05 (0.212; 0.56) | 0.02 (0.472; 0.71) | 0.05 (0.236; 0.56) |
| Degree area | $\epsilon^2$ | 31 | 29 | 0.11 (0.348; 0.65) | 0.15 (0.201; 0.56) | 0.17 (0.199; 0.56) | 0.21 (0.112; 0.56) |
| Research focus | $\rho$ | 32 | 30 | 0.06 (0.738; 0.88) | -0.02 (0.917; 0.97) | 0.24 (0.202; 0.56) | 0.19 (0.318; 0.64) |
| Number of publications | $\rho$ | 33 | 31 | 0.11 (0.529; 0.72) | 0.13 (0.465; 0.71) | 0.02 (0.923; 0.97) | -0.13 (0.476; 0.71) |
| Published a statistical analysis | $r_{\mathrm{rb}}$ | 22 | 21 | 0.25 (0.469; 0.71) | 0.11 (0.766; 0.88) | 0.44 (0.248; 0.56) | 0.30 (0.451; 0.71) |
| Published a genomic analysis | $r_{\mathrm{rb}}$ | 22 | 21 | 0.41 (0.183; 0.56) | 0.36 (0.240; 0.56) | 0.43 (0.173; 0.56) | 0.30 (0.342; 0.65) |
| Published a single-cell analysis | $r_{\mathrm{rb}}$ | 22 | 21 | 0.69 (0.037; 0.56) | 0.58 (0.081; 0.56) | 0.47 (0.165; 0.56) | 0.56 (0.098; 0.56) |
| Undergraduate statistics courses | $\rho$ | 33 | 31 | 0.24 (0.183; 0.56) | 0.03 (0.877; 0.96) | 0.07 (0.722; 0.88) | -0.15 (0.418; 0.71) |
| Graduate statistics courses | $\rho$ | 33 | 31 | 0.12 (0.505; 0.72) | 0.09 (0.620; 0.83) | 0.07 (0.706; 0.88) | -0.20 (0.271; 0.58) |
| Single-cell familiarity before the course | $\rho$ | 33 | 31 | 0.20 (0.254; 0.56) | 0.22 (0.226; 0.56) | 0.19 (0.308; 0.64) | 0.24 (0.198; 0.56) |
| Single-cell familiarity after the course | $\rho$ | 33 | 31 | 0.15 (0.420; 0.71) | 0.21 (0.251; 0.56) | -0.00 (0.994; 0.99) | 0.04 (0.843; 0.94) |
| Belief that scRNA-seq captures cell types | $\rho$ | 33 | 31 | 0.32 (0.065; 0.56) | 0.11 (0.527; 0.72) | 0.24 (0.199; 0.56) | -0.17 (0.372; 0.68) |
| Belief that Seurat is reliable | $\rho$ | 33 | 31 | 0.05 (0.772; 0.88) | -0.12 (0.503; 0.72) | 0.01 (0.975; 0.99) | -0.26 (0.162; 0.56) |
| Confidence in own results | $\rho$ | 33 | 31 | 0.06 (0.732; 0.88) | -0.06 (0.730; 0.88) | -0.01 (0.945; 0.98) | -0.26 (0.160; 0.56) |

*Notes.* Cells report effect estimate (unadjusted $P$; adjusted $P$). $n_1$ and $n_2$ indicate sample sizes for tasks 1 and 2. Effect measures: $\epsilon^2$ for Kruskal–Wallis tests, $\rho$ for Spearman correlations, and $r_{\mathrm{rb}}$ for Wilcoxon rank-sum tests. Adjusted $P$-values are reproduced from the source file.

**Table S5: Seurat functions with multiple parameter values explored and annotation agreement.**

| Characteristic | $n_1$ | $n_2$ | Bone marrow task 1 | | Bone marrow task 2 | |
|---|---|---|---|---|---|---|
| | | | Fine-grained | Coarser | Fine-grained | Coarser |
| Quality control | 32 | 30 | 0.18 (0.451; 0.91) | 0.00 (1.000; 1.00) | 0.07 (0.796; 0.91) | -0.35 (0.153; 0.91) |
| NormalizeData | 32 | 30 | -0.17 (0.546; 0.91) | -0.17 (0.546; 0.91) | 0.16 (0.678; 0.91) | 0.19 (0.628; 0.91) |
| SCTransform | 32 | 30 | 0.29 (0.377; 0.91) | -0.14 (0.669; 0.91) | 0.08 (0.831; 0.91) | -0.17 (0.604; 0.91) |
| FindVariableFeatures | 32 | 30 | 0.14 (0.640; 0.91) | 0.17 (0.568; 0.91) | 0.10 (0.784; 0.91) | 0.25 (0.446; 0.91) |
| RunPCA | 32 | 30 | 0.17 (0.448; 0.91) | -0.07 (0.770; 0.91) | 0.07 (0.763; 0.91) | -0.23 (0.302; 0.91) |
| FindNeighbors | 32 | 30 | 0.05 (0.835; 0.91) | -0.14 (0.506; 0.91) | 0.04 (0.867; 0.92) | -0.19 (0.403; 0.91) |
| FindClusters | 32 | 30 | 0.07 (0.759; 0.91) | -0.12 (0.591; 0.91) | 0.08 (0.738; 0.91) | -0.01 (0.967; 0.99) |
| RunUMAP | 32 | 30 | -0.06 (0.792; 0.91) | -0.25 (0.242; 0.91) | 0.12 (0.586; 0.91) | -0.12 (0.586; 0.91) |
| RunTSNE | 32 | 30 | 0.36 (0.267; 0.91) | 0.23 (0.476; 0.91) | 0.17 (0.604; 0.91) | -0.10 (0.784; 0.91) |

*Notes.* Cells report rank-biserial correlation (unadjusted $P$; adjusted $P$) from Wilcoxon rank-sum tests. $n_1$ and $n_2$ indicate sample sizes for tasks 1 and 2; – indicates an unavailable result in the source file. Adjusted $P$-values are reproduced from the source file.

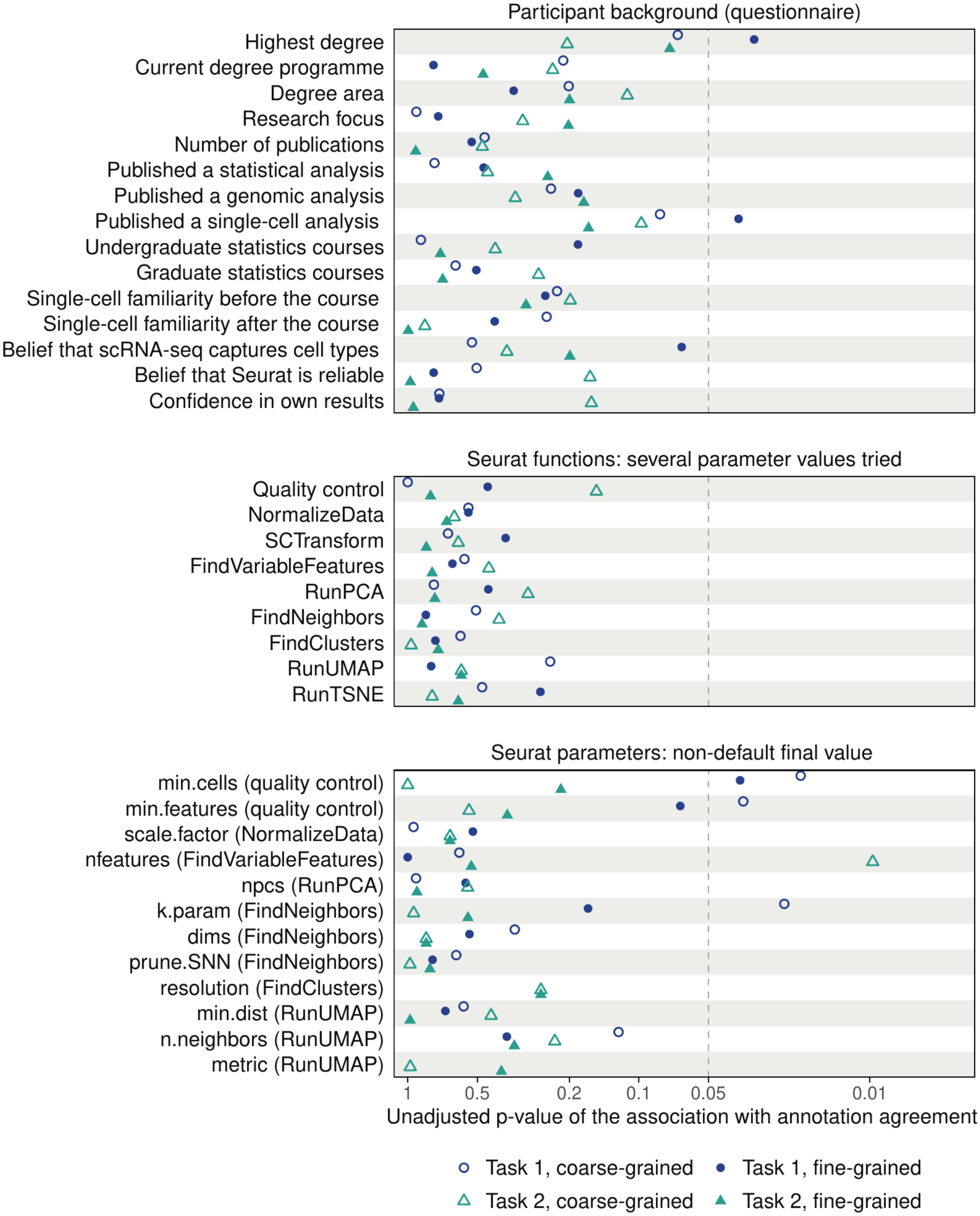

**Figure S5: Unadjusted p-values for associations of participant backgrounds, Seurat parameter tuning, and final parameter choices with annotation agreement across two bone marrow tasks at fine-grained and coarser resolutions.** The dashed line indicates $p = 0.05$.

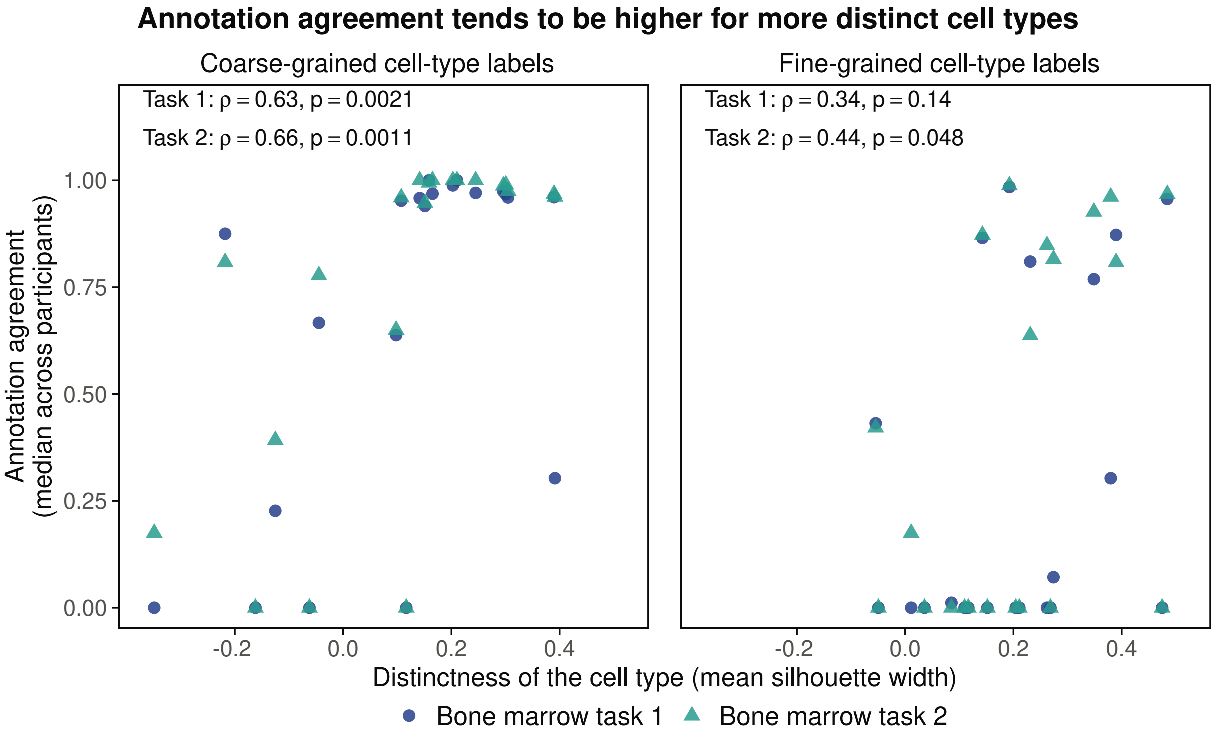

**Figure S6: Relationship between cell-type distinctness (mean silhouette width) and median annotation agreement across participants at coarser and fine-grained resolutions.** Spearman correlation coefficients and p-values are shown for each task.

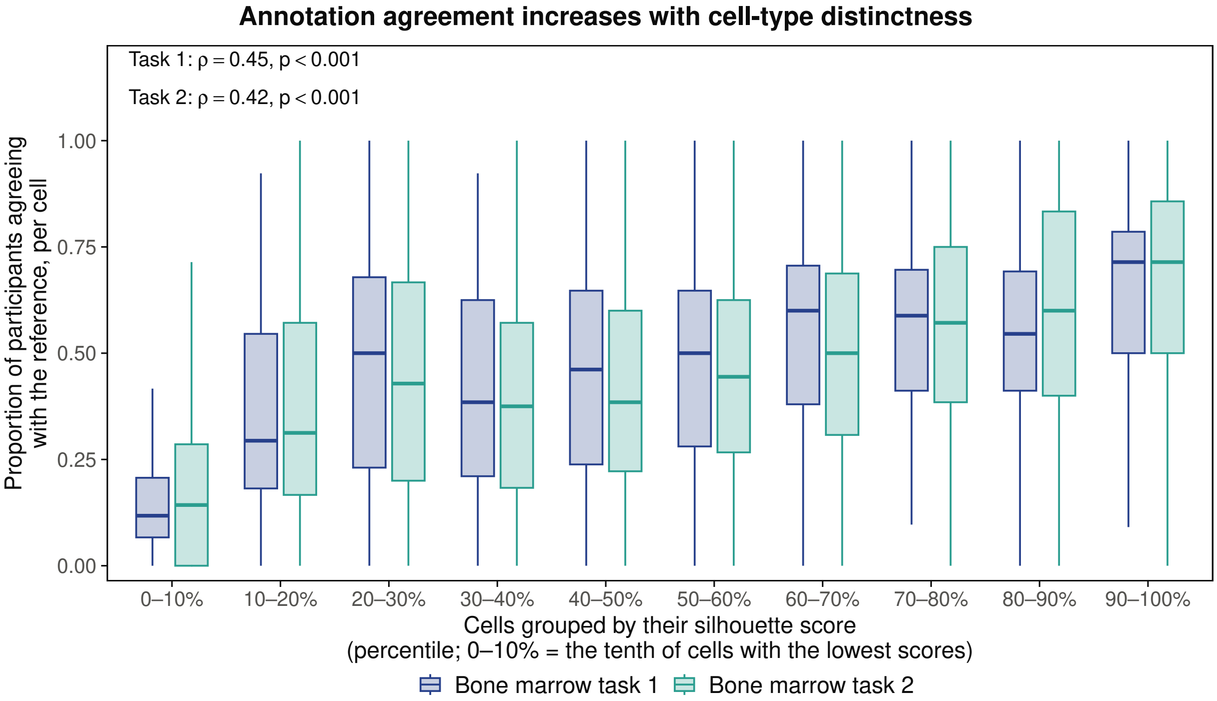

**Figure S7: Distribution of per-cell annotation agreement across deciles of silhouette scores for two bone marrow tasks. Spearman correlation coefficients and p-values summarize the association between cell-level distinctness and annotation agreement.** Spearman correlation coefficients and p-values summarize the association between cell-level distinctness and annotation agreement.

**Table S6: Final Seurat parameter choices and annotation agreement.**

| Characteristic | $n_1$ | $n_2$ | Bone marrow task 1 | | Bone marrow task 2 | |
|---|---|---|---|---|---|---|
| | | | Fine-grained | Coarser | Fine-grained | Coarser |
| min.cells (quality control) | 31 | 29 | 0.67 (0.036; 0.35) | 0.74 (0.020; 0.35) | 0.40 (0.217; 0.98) | 0.00 (1.000; 1.00) |
| min.features (quality control) | 31 | 29 | 0.67 (0.066; 0.53) | 0.76 (0.035; 0.35) | 0.33 (0.371; 0.98) | -0.23 (0.543; 0.98) |
| scale.factor (NormalizeData) | 24 | 23 | -0.20 (0.522; 0.98) | 0.03 (0.943; 1.00) | -0.16 (0.656; 0.98) | -0.16 (0.656; 0.98) |
| nfeatures (FindVariableFeatures) | 23 | 22 | 0.00 (1.000; 1.00) | 0.18 (0.598; 0.98) | 0.20 (0.531; 0.98) | 0.79 (0.010; 0.35) |
| npcs (RunPCA) | 31 | 29 | 0.13 (0.562; 0.98) | 0.03 (0.920; 1.00) | 0.03 (0.912; 1.00) | -0.14 (0.550; 0.98) |
| k.param (FindNeighbors) | 30 | 28 | -0.32 (0.166; 0.98) | -0.52 (0.023; 0.35) | 0.14 (0.549; 0.98) | 0.02 (0.943; 1.00) |
| dims (FindNeighbors) | 30 | 28 | 0.18 (0.540; 0.98) | 0.28 (0.344; 0.98) | 0.06 (0.832; 1.00) | -0.06 (0.832; 1.00) |
| prune.SNN (FindNeighbors) | 30 | 28 | 0.09 (0.781; 1.00) | -0.15 (0.616; 0.98) | 0.08 (0.801; 1.00) | 0.02 (0.978; 1.00) |
| resolution (FindClusters) | – | 28 | – | – | -0.41 (0.265; 0.98) | -0.41 (0.265; 0.98) |
| min.dist (RunUMAP) | 31 | 29 | 0.12 (0.687; 1.00) | -0.17 (0.573; 0.98) | -0.02 (0.977; 1.00) | 0.23 (0.436; 0.98) |
| n.neighbors (RunUMAP) | 31 | 29 | -0.21 (0.372; 0.98) | -0.36 (0.122; 0.84) | -0.25 (0.346; 0.98) | -0.31 (0.231; 0.98) |
| dims (RunUMAP) | 30 | 28 | 0.24 (0.352; 0.98) | -0.01 (1.000; 1.00) | 0.11 (0.716; 1.00) | -0.17 (0.557; 0.98) |
| metric (RunUMAP) | – | 29 | – | – | -0.28 (0.393; 0.98) | 0.02 (0.975; 1.00) |

*Notes.* Each entry gives the rank-biserial correlation (unadjusted $P$; adjusted $P$) from a Wilcoxon rank-sum test. Each test compares the Seurat 5.0.3 default with all other final settings combined. For `RunUMAP(dims)`, which has no fixed default, the reference setting was `1:15`, the most common setting in Task 1. The tie between `1:10` and `1:15` in Task 2 was resolved using their combined frequencies across tasks. Positive correlations indicate higher annotation agreement among participants who used a setting other than the reference. $n_1$ and $n_2$ are the numbers of participants included in the tests for Tasks 1 and 2. A dash indicates fewer than three participants in at least one comparison group. $P$-values were adjusted using the Benjamini–Hochberg procedure across all 48 parameter tests, including both tasks and both annotation resolutions.

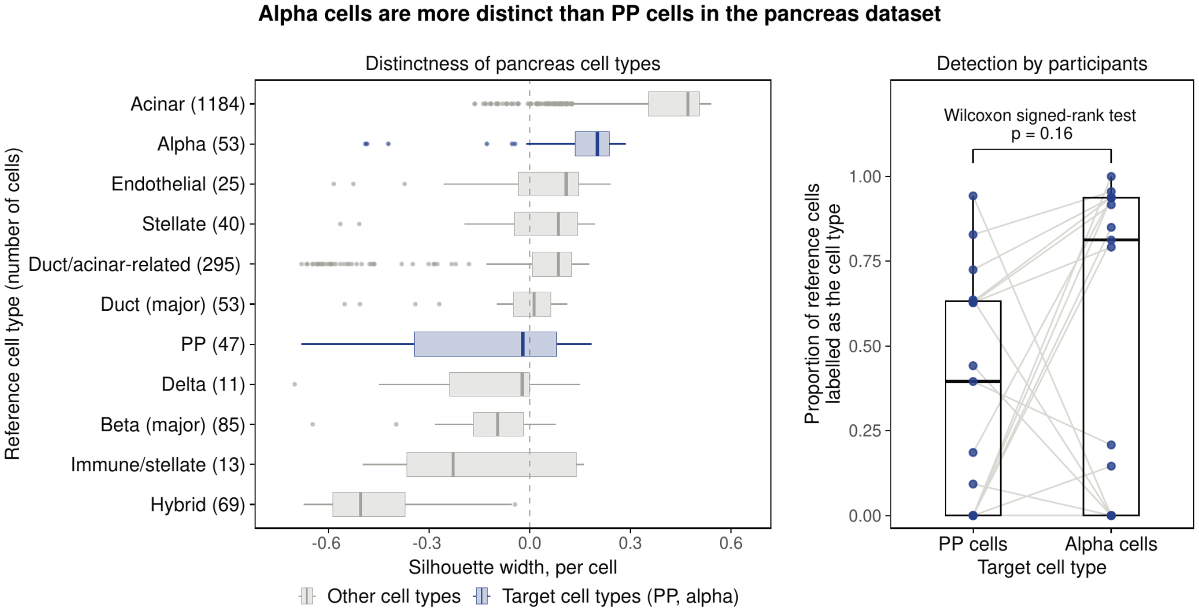

**Figure S8: Comparison of cell-type distinctness and participant detection of PP and alpha cells in the pancreas dataset.** Left: Distribution of per-cell silhouette widths for each reference cell type, with PP and alpha cells highlighted in blue. Numbers in parentheses indicate the number of cells of each reference cell type. Higher silhouette widths indicate greater separation from other cell types, and the dashed line indicates zero. Right: Proportion of reference PP and alpha cells correctly labeled by each participant. Gray lines connect measurements from the same participant. The difference in detection between the two cell types was assessed using a paired Wilcoxon signed-rank test ($P = 0.16$).
